# EpiFold predicts chromatin organization across genomic scales and biological settings

**DOI:** 10.64898/2026.12.04.770559

**Authors:** Shaojun Yu, Josiah Hiu-yuen Wong, Hengqiang Zhao, Feng Yue

## Abstract

Recent advances in deep learning have made it possible to predict three-dimensional (3D) genome organization from DNA sequence. However, it remains unclear how accurately DNA sequence alone can predict contacts associated with active or repressive histone modifications and how much matched epigenomic data improve these predictions. Here we present EpiFold, a deep learning framework that predicts cis and trans chromatin contact maps from DNA sequence alone or together with genomic and epigenomic profiles. EpiFold outperforms existing models in predicting Hi-C and Micro-C maps across multiple cell types under matched benchmark conditions, with further gains from longer genomic contexts and additional epigenomic inputs. We show that EpiFold can also accurately predict HiChIP and ChIA-PET contact maps for different histone modifications (such as H3K27ac and H3K27me3) and proteins when the corresponding ChIP-seq profiles are provided, and we quantify how much each profile improves prediction over sequence-only models. Finally, EpiFold predicts changes in chromatin contacts associated with structural variants and patient-specific copy-number alterations. Together, these results establish EpiFold as a framework for predicting chromatin interactions and assessing how changes in chromatin state and genome sequence are reflected in 3D genome organization.

## Introduction

The three-dimensional organization of the genome plays an important role in gene regulation, DNA replication timing and genome stability^1–3^. High-throughput chromosome conformation assays such as Hi-C and Micro-C reveal compartments, topologically associating domains (TADs) and loops across the genome^4,5^, while enrichment-based assays such as HiChIP and ChIA-PET detect contacts associated with specific chromatin-bound proteins or histone modifications^6,7^. It has been shown that both the underlying sequence and chromatin state can impact 3D genome organization. For example, CTCF motif orientation and pairing play a critical role in chromatin loop formation^4,8^. Chromatin contacts also vary with cell state, and changes in enhancer-associated chromatin activity can accompany changes in enhancer–promoter contacts^9^. Structural variation can further reshape regulatory contacts. In enhancer hijacking, chromosomal rearrangements create new enhancer–promoter contacts that can activate oncogenes^10–13^. These observations highlight the need to consider DNA sequence, chromatin state and genomic variation together when interpreting chromatin contact patterns.

Deep learning models have recently been developed to predict chromatin contacts from DNA sequence alone or in combination with epigenomic profiles. Akita and deepC showed that local folding patterns can be predicted from DNA sequence alone, and Orca extended sequence-based prediction to whole chromosomes and captured the effects of structural variants on genome folding^14–16^. C.Origami combined DNA sequence with CTCF binding and chromatin accessibility profiles to predict cell-type-specific Hi-C contact maps, while TwinC used DNA sequence for binary classification of inter-chromosomal contacts^17,18^. However, existing models are designed for particular inputs and genomic scales, which can limit their direct reuse for new tasks, such as predicting contacts over longer genomic windows at the same resolution. Differences in inputs and prediction targets also make it difficult to assess how well DNA sequence alone predicts contacts associated with active or repressive histone modifications and how much matched epigenomic data improve those predictions.

Here we present EpiFold, a unified framework for predicting *cis* and *trans* chromatin contact maps from DNA sequence alone or together with additional genomic tracks. Across cell types and evaluation metrics, EpiFold outperformed established models when evaluated using the same settings. We found that extending the genomic context improved local contact prediction and allowed EpiFold to capture longer-range interactions at the same resolution. EpiFold can predict whole-chromosome contact maps and also the changes in chromatin contacts associated with structural variants and patient-specific copy-number alterations. EpiFold’s versatility allowed us to assess how much matched ChIP-seq profiles improve contact prediction across assays targeting different proteins and histone marks, and whether patient-specific copy-number profiles improve prediction. More broadly, EpiFold provides a framework for studying how DNA sequence, chromatin state and genomic variation contribute to chromosome folding across scales.

## Results

### Overall design of EpiFold

To predict chromatin contact maps, EpiFold first divides the genomic region into bins whose size matches the target map resolution (Fig. 1a). DNA sequence and optional one-dimensional signals, including chromatin accessibility, ChIP-seq and copy number, are aligned to these bins and processed by a shared encoder to extract local features. The Transformer layers integrate information across bins, and the resulting representations are converted into pairwise features and decoded into a contact map. This separation of local feature extraction from interaction modeling allows EpiFold to accommodate different genomic context lengths while retaining the same local encoding module. The same encoder can also process regions from different chromosomes to predict inter-chromosomal contacts (Methods).

**Figure 1.**
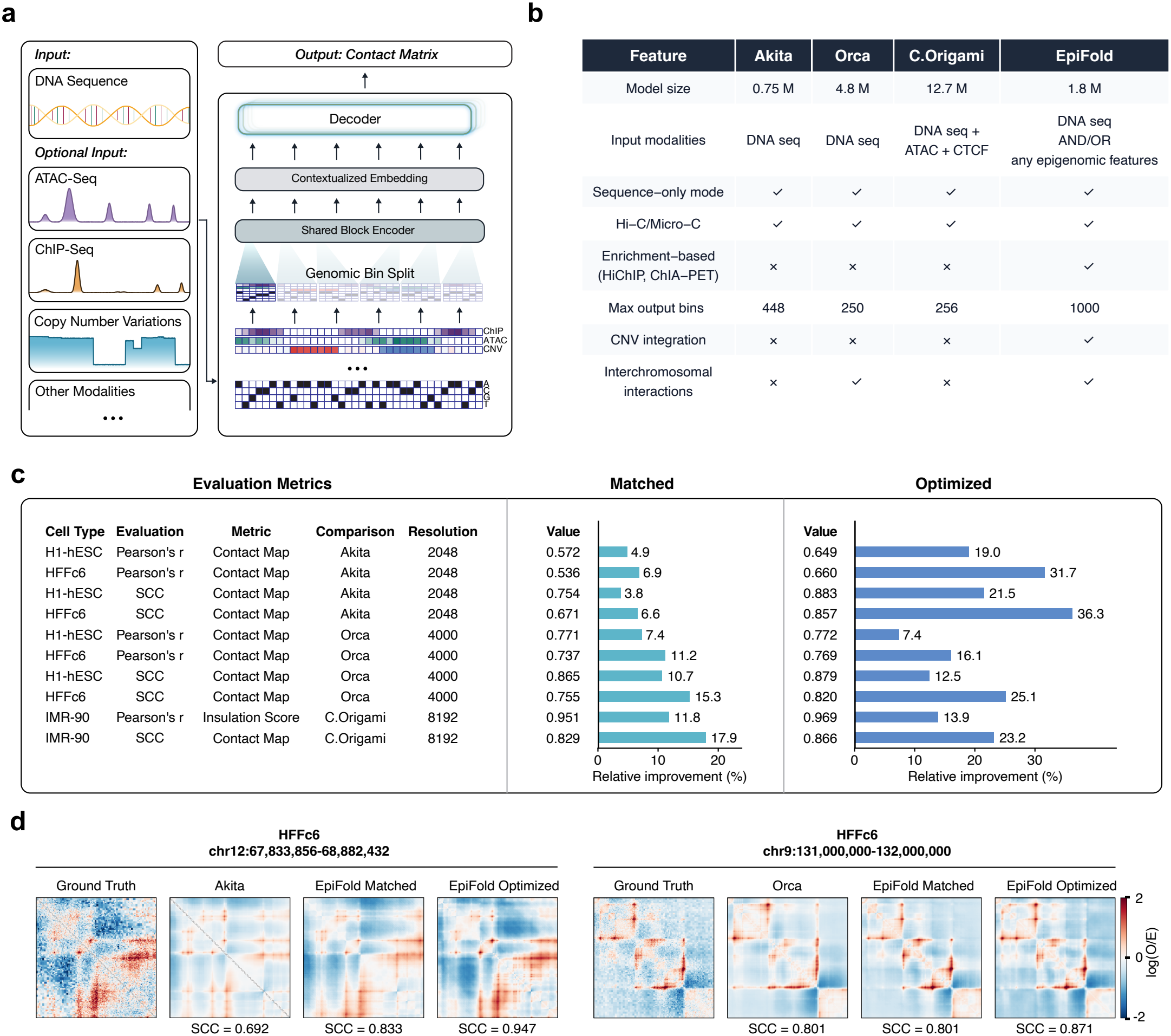
EpiFold architecture and comparison with pretrained 3D genome predictors. a, EpiFold architecture. DNA sequence and optional one-dimensional genomic or epigenomic tracks are split into bins aligned to the target contact-map resolution, encoded with a shared block encoder, contextualized across the genomic region and decoded into a two-dimensional contact map. b, Comparison of model capabilities and input configurations for Akita, Orca, C.Origami and EpiFold. The benchmark-specific Orca comparison uses its local prediction level; the capability table separately indicates that Orca supports chromosome-scale and inter-chromosomal prediction. c, Matched and optimized EpiFold benchmark performance relative to Akita, Orca and C.Origami. Matched denotes the standard EpiFold configuration for each benchmark. We used each published baseline without retraining and evaluated EpiFold and the corresponding baseline on the same test data. In the optimized configuration, EpiFold used additional epigenomic inputs for Akita or a longer input window for Orca and C.Origami. d, Representative HFFc6 contact maps for the Akita and Orca comparisons. O/E, observed/expected; SCC, stratum-adjusted correlation coefficient.

First, we compared EpiFold with three published models for chromatin contact prediction: Akita, Orca and C.Origami. For each comparison, we used the published baseline without retraining and compared its predictions with those of EpiFold on the same held-out data. The matched comparisons used the 1-Mb Akita task, the 1-Mb prediction level of Orca and the approximately 2.1-Mb C.Origami task (Fig. 1b,c). Depending on the benchmark, we evaluated agreement with experimental data using contact-map Pearson correlation, the stratum-adjusted correlation coefficient (SCC)^19^, or Pearson correlation of insulation scores. Across all ten comparisons, the standard EpiFold configuration outperformed the corresponding pretrained model, with relative gains of 3.8–17.9% (Fig. 1c and Supplementary Fig. 1).

We next tested whether EpiFold could leverage additional epigenomic information or longer genomic context to further improve prediction while keeping the evaluation targets unchanged. For the comparison with Akita, we trained EpiFold with ChIP-seq profiles from the same cell type. For the comparison with Orca and C.Origami, we extended EpiFold’s input context to 4 Mb and 8 Mb, respectively, while evaluating the same central regions. The optimized EpiFold models yielded relative improvements of 7.4–36.3% over the corresponding pretrained baselines, compared with 3.8–17.9% for the standard EpiFold configurations (Fig. 1c). We illustrated several representative contact maps with these optimized configurations in Fig. 1d and Supplementary Fig. 2a,b. Notably, EpiFold achieved these gains with approximately 1.8 million trainable parameters, fewer than Orca and C.Origami (Fig. 1b).

We next applied EpiFold to chromosome-scale prediction and to the analysis of genomic variants. Using sequence features from the 4-Mb EpiFold model, a separately trained chromosome-scale model captured the broad contact patterns observed by Hi-C on chromosome 10 in H1-hESCs at 256-kb resolution (Supplementary Fig. 3a). Using the saturation-mutagenesis approach described for Akita, we found that substitutions within a CTCF motif altered the predicted local contact pattern (Supplementary Fig. 2c,d). We also tested whether EpiFold could predict changes in 3D genome organization induced by structural rearrangements. At C21S4, both the experimental Hi-C maps and EpiFold predictions showed local changes in chromatin contacts following insertion of a boundary element (Supplementary Fig. 3b). We further examined enhancer hijacking in leukemia sample SJAUL068292, which harbors the previously reported CCDC26/BENC–BCL11B translocation^12^. In derivative-chromosome coordinates, EpiFold predicted contacts between the BENC region and BCL11B near the contact enrichment observed in the reconstructed HiChIP map (Supplementary Fig. 3c).

EpiFold thus improved on published benchmarks and could be applied to both chromosome-scale contact prediction and the analysis of local folding changes associated with genomic variants.

### Longer genomic windows improve local contact prediction and capture long-range loops

Building on the benchmark gains from longer inputs, we systematically evaluated the effects of genomic context using HFFc6 Micro-C data^5^. Unlike Orca’s multiscale design, which uses coarser resolutions for larger genomic ranges, EpiFold expands its prediction window without changing the output resolution. We trained models with 2-, 4-, 8- and 10-Mb inputs at a fixed 10-kb resolution using the same matched epigenomic inputs.

On held-out chromosomes 11 and 12, the 4-, 8- and 10-Mb models had higher median SCCs and better agreement with experimental insulation profiles than the 2-Mb model, with relatively small differences among the three longer windows (Fig. 2a,b). For local interactions within 600 kb, predictions from the longer-window models also had higher Pearson correlations with the experimental Micro-C data. The 4-Mb window already captured most of this gain (Fig. 2c). At a representative locus on chromosome 11, SCC increased from 0.808 with a 2-Mb window to 0.911 with a 4-Mb window. The 8- and 10-Mb models also captured a loop spanning several megabases, with SCCs of 0.927 and 0.932 across their respective windows (Fig. 2d).

**Figure 2.**
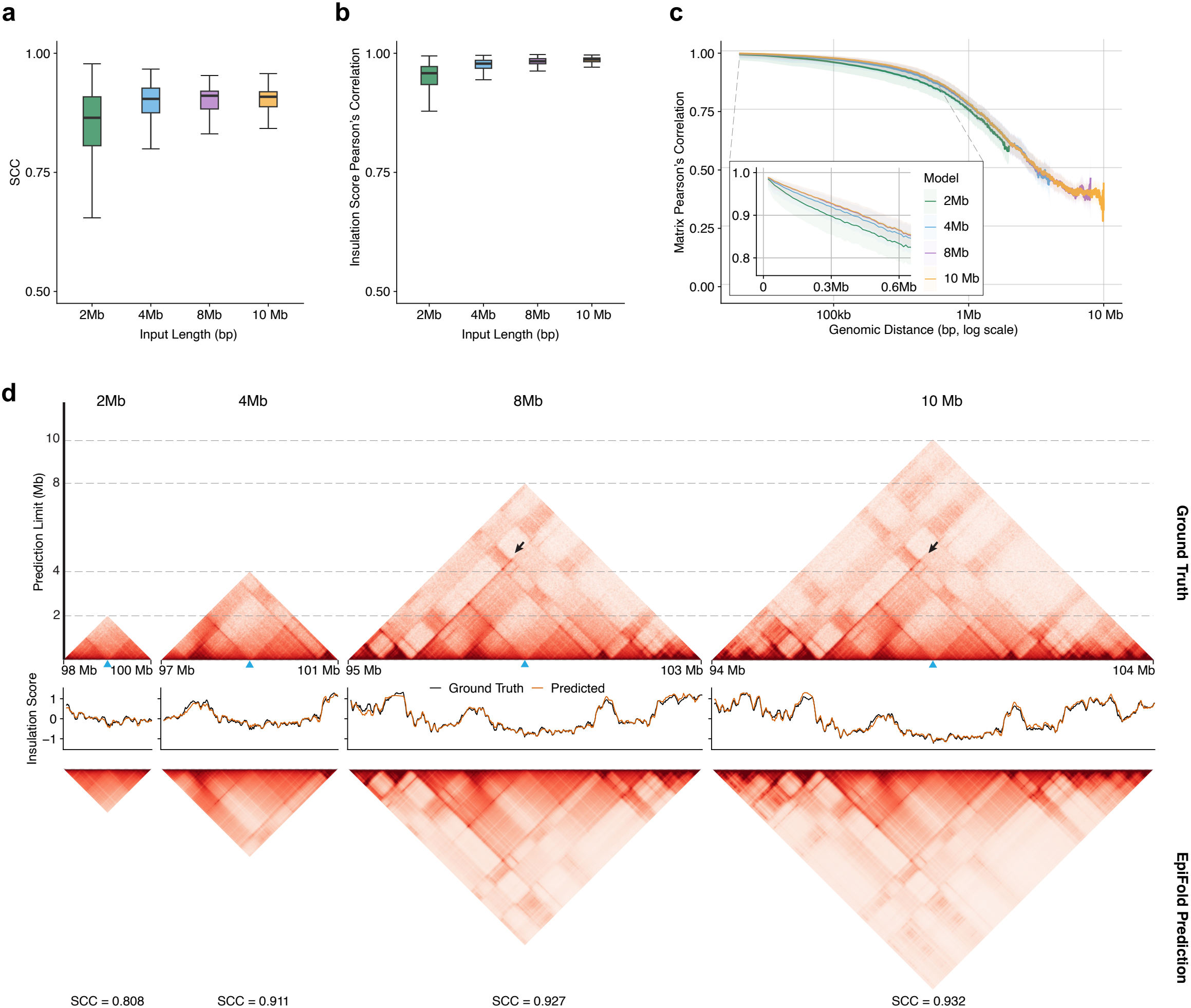
Longer genomic context improves contact prediction at constant resolution. a,b, SCC (a) and Pearson correlation between predicted and experimental insulation profiles (b) for EpiFold models predicting HFFc6 Micro-C with increasing genomic contexts at a fixed 10-kb resolution. Evaluation is performed on held-out test regions from chromosomes 11 and 12. c, Distance-stratified Pearson correlation between predicted and experimental contact values. Lines show pooled Pearson correlations, with shading indicating approximate 95% confidence bands. The inset shows short-range interactions. d, Nested experimental HFFc6 Micro-C maps and EpiFold predictions for 2-, 4-, 8- and 10-Mb windows centered at 99 Mb on chromosome 11 (hg38), with experimental and predicted insulation profiles shown between the maps. Arrows highlight long-range structures.

We also evaluated the effect of window size in HCT116 H3K27ac HiChIP data^20^, in which a subset of loops spanned more than 2 Mb (Supplementary Fig. 4a). Median SCCs were similar across the 2-, 4- and 8-Mb windows (Supplementary Fig. 4b). At the chromosome 11 locus shown, the 8-Mb model captured long-range contacts beyond the coverage of the smaller windows (Supplementary Fig. 4c).

### EpiFold predicts enrichment-based contact maps

To examine whether DNA sequence alone can predict enrichment-based contact maps and how much matched ChIP-seq profiles improve prediction, we analyzed six enrichment-based contact maps in HCT116 cells: H3K27ac and H3K27me3 HiChIP, H3K4me3 Micro-C-ChIP (MC-ChIP)^21^, and CTCF, RNAP2 and RAD21 ChIA-PET^22^. For each assay, we trained EpiFold models using sequence alone (Seq-only) or sequence with the target-matched ChIP-seq profile (Seq+ChIP), keeping the architecture, training regions and contact-map targets otherwise unchanged.

Interestingly, at the *MYC* locus, Seq-only predictions captured much of the CTCF- and RAD21-associated structure but poorly resolved H3K27me3- and RNAP2-associated patterns. Adding matched ChIP-seq profiles substantially improved prediction of the latter two patterns (Fig. 3a). We observed that adding the matched ChIP-seq data improved SCC across held-out genomic windows for all six assays (Fig. 3b). Relative gains over the Seq-only models were largest for RNAP2 (113.9%) and H3K27me3 (113.4%), followed by H3K27ac (73.3%), H3K4me3 (34.8%), RAD21 (28.2%) and CTCF (21.4%).

**Figure 3.**
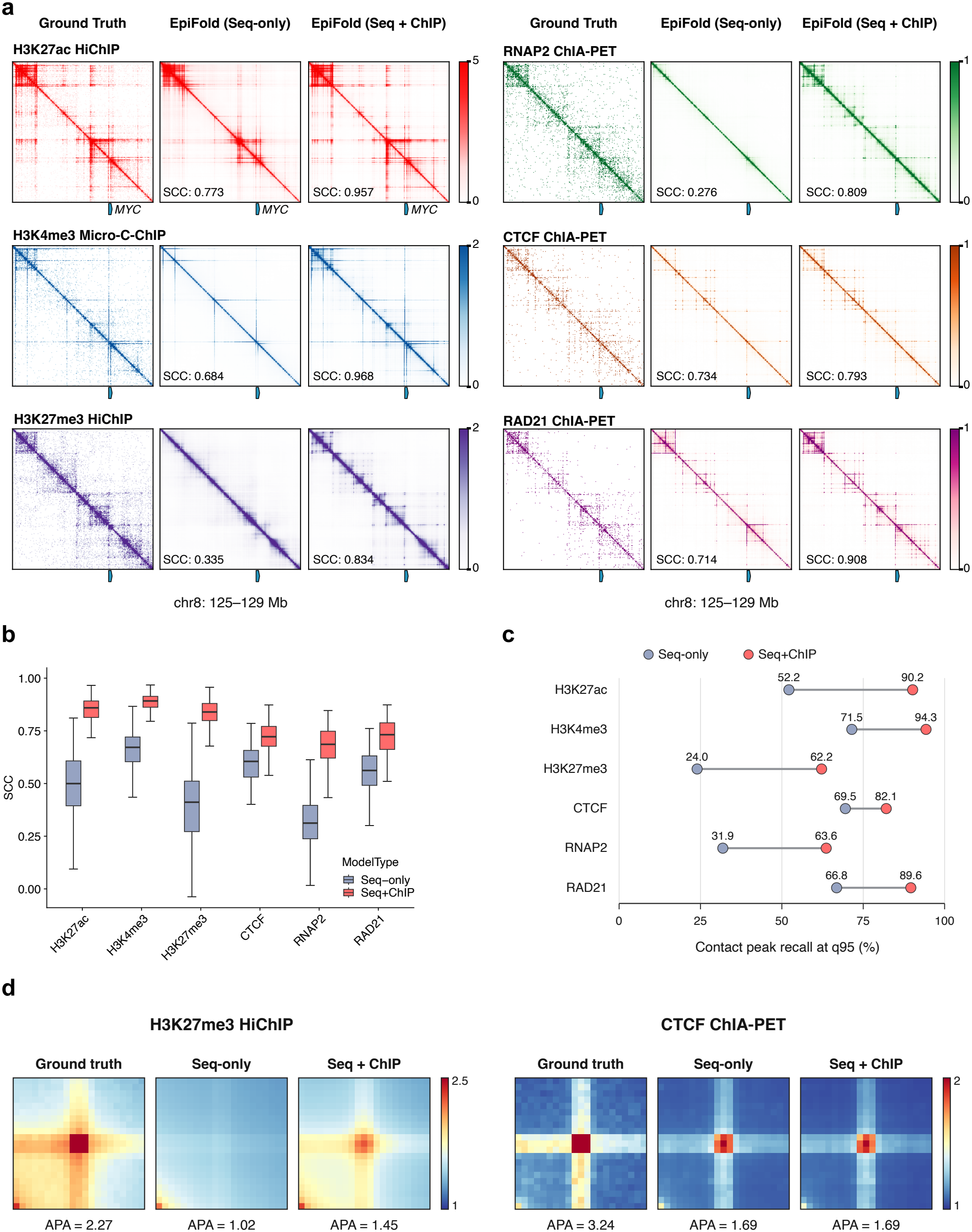
Matched ChIP input improves contact prediction across six assays. a, Representative contact maps at the MYC locus. Ground truth, Seq-only and Seq+ChIP predictions are shown for all six assays. b, SCC across held-out HCT116 windows for Seq-only and Seq+ChIP EpiFold models predicting H3K27ac and H3K27me3 HiChIP, H3K4me3 Micro-C-ChIP (MC-ChIP), and CTCF, RNAP2 and RAD21 ChIA-PET. c, Recall of experimental contact peaks on chromosomes 11 and 12. For each assay, contact peaks were called from local maxima above the 95th percentile (q95) of experimental enrichment scores (Methods). Points show the percentage of these peaks recovered by each model. A peak was recovered if its predicted enrichment score reached or exceeded the q95 of that model’s scores at the shared background sites. Supplementary Fig. 5a shows recall across thresholds. d, Aggregate peak analysis (APA) for H3K27me3 HiChIP and CTCF ChIA-PET included all experimental contact peaks defined in c, regardless of whether either model recovered them. Each triplet uses the same peaks and color scale (mean contact count + 1, logarithmic scale). APA scores are shown below the maps.

Next, we compared the fraction of experimentally detected contact peaks recovered by each model at the same coordinates on chromosomes 11 and 12. For each model, we counted a peak as recovered if its predicted enrichment score was at or above the 95th percentile (q95) of that model’s scores at the shared background sites (Methods). At q95, sequence alone recovered 67–72% of CTCF, RAD21 and H3K4me3 contact peaks, compared with 24.0% for H3K27me3 and 31.9% for RNAP2. Matched ChIP-seq profiles increased recall in all six assays. The largest gains were for H3K27me3 (24.0% to 62.2%) and H3K27ac (52.2% to 90.2%), about 38 percentage points each, followed by RNAP2 (31.9% to 63.6%). CTCF showed the smallest gain (69.5% to 82.1%) (Fig. 3c). Seq+ChIP recall remained higher than Seq-only recall in every assay across all 37 thresholds tested from q90 to q99 (Supplementary Fig. 5a).

We then performed aggregate peak analysis (APA) for the same contact peaks to compare Seq-only and Seq+ChIP predictions, including all experimental contact peaks regardless of recovery by either model. For H3K27me3, the APA score rose from 1.02 with sequence alone to 1.45 with matched ChIP-seq, compared with 2.27 in the experimental map (Fig. 3d). Matched ChIP-seq also increased central enrichment for H3K27ac, H3K4me3, RNAP2 and RAD21 (Supplementary Fig. 5b). For CTCF, both models had an APA score of 1.69 despite the increase in recall (Fig. 3c,d).

These results suggest that chromatin interactions associated with CTCF, RAD21 and H3K4me3 are more predictable from DNA sequence alone, whereas predictions for H3K27ac- and H3K27me3-associated interactions benefit most from information about cell-specific chromatin state.

### EpiFold predicts inter-chromosomal contact landscapes

Orca previously demonstrated that inter-chromosomal contacts can be predicted from DNA sequence^16^. Here, we asked whether EpiFold could predict inter-chromosomal Hi-C contact maps from DNA sequence and H3K27ac profiles. For each pair of 10-Mb regions on different chromosomes, EpiFold predicted a 100 × 100 contact map at 100-kb resolution (Fig. 4a). We evaluated these predictions using Hi-C data from HCT116 RAD21 degron cells after 6 h of auxin treatment (4DN accession 4DNFILP99QJS)^23^.

**Figure 4.**
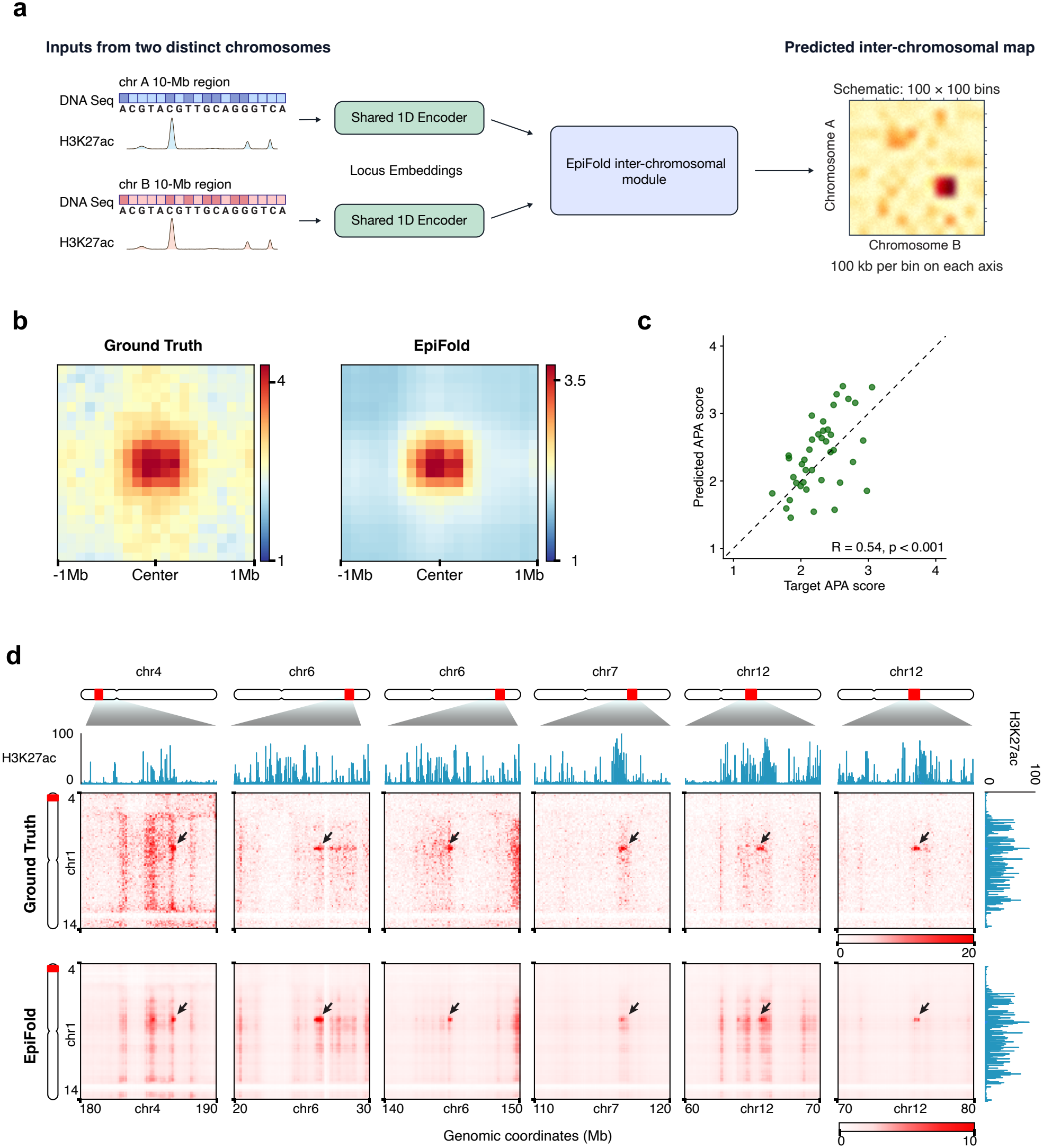
EpiFold predicts quantitative inter-chromosomal contact landscapes. a, Inter-chromosomal EpiFold formulation for HCT116 RAD21-mAID cells after 6 h of auxin treatment. Two loci from different chromosomes are represented by DNA sequence and H3K27ac signal, encoded with the same shared one-dimensional encoder and decoded as a quantitative inter-chromosomal contact map. b, Aggregate experimental and EpiFold-predicted contact enrichment centered on reported inter-chromosomal interactions held out from model training. c, Comparison of experimental and predicted APA scores across the same held-out reported interactions; the dashed line indicates equal scores. d, Representative experimental and predicted inter-chromosomal maps for held-out locus pairs, with H3K27ac signal tracks shown along the paired genomic regions.

The genome was partitioned into non-overlapping 10-Mb loci, and locus pairs from distinct chromosomes were randomly divided into training, validation and test sets at an 80:10:10 ratio. To provide a focused held-out evaluation on experimentally supported trans contacts, the split was additionally constrained so that 40 randomly selected inter-chromosomal interactions reported in the source study were assigned to the test set. Aggregate contact enrichment and per-interaction APA scores were then evaluated at these held-out reported interaction coordinates (Fig. 4b,c). EpiFold recovered the corresponding contact enrichment and predicted APA scores tracked experimental interaction strength. Representative predictions reproduced localized interaction features and broader row- and column-structured contact preferences across chromosome pairs with distinct H3K27ac landscapes (Fig. 4d). Larger trans-contact maps could also be reconstructed by concatenating adjacent regional predictions (Supplementary Fig. 6).

These results show that EpiFold can use DNA sequence and H3K27ac profiles to predict contact intensity between individual bin pairs on different chromosomes.

### Copy-number-aware modeling reconstructs patient-specific cancer contact maps

Cancer genomes frequently harbor copy-number alterations and other structural variants that can alter 3D genome organization^24^. We therefore asked whether incorporating patient-specific copy-number profiles improves prediction of contact maps in cancer. For this task, we used matched H3K27ac HiChIP data and deep whole-genome sequencing data from five breast tumors^25^. For each patient, we trained otherwise identical EpiFold models using DNA sequence alone or DNA sequence plus the patient-specific CNV profile.

Across held-out genomic windows, inclusion of CNV consistently shifted predictions toward higher SCC, and the improvement was observed both for windows containing a copy-number alteration and for windows classified as copy neutral (Fig. 5a). For example, at the ERBB2 locus, the five tumors showed distinct amplification patterns, and SCCs ranged from 0.358 to 0.695 for the sequence-only models and from 0.644 to 0.855 for the CNV-aware models (Fig. 5b). At the FGFR1 locus in tumor 94AF19F0, total copy number was two throughout the 4-Mb test window, yet the CNV-aware model achieved an SCC of 0.813 compared with 0.262 for the sequence-only model (Supplementary Fig. 7a). These observations suggest that including CNV information during training can improve chromatin contact prediction even in copy-neutral regions.

**Figure 5.**
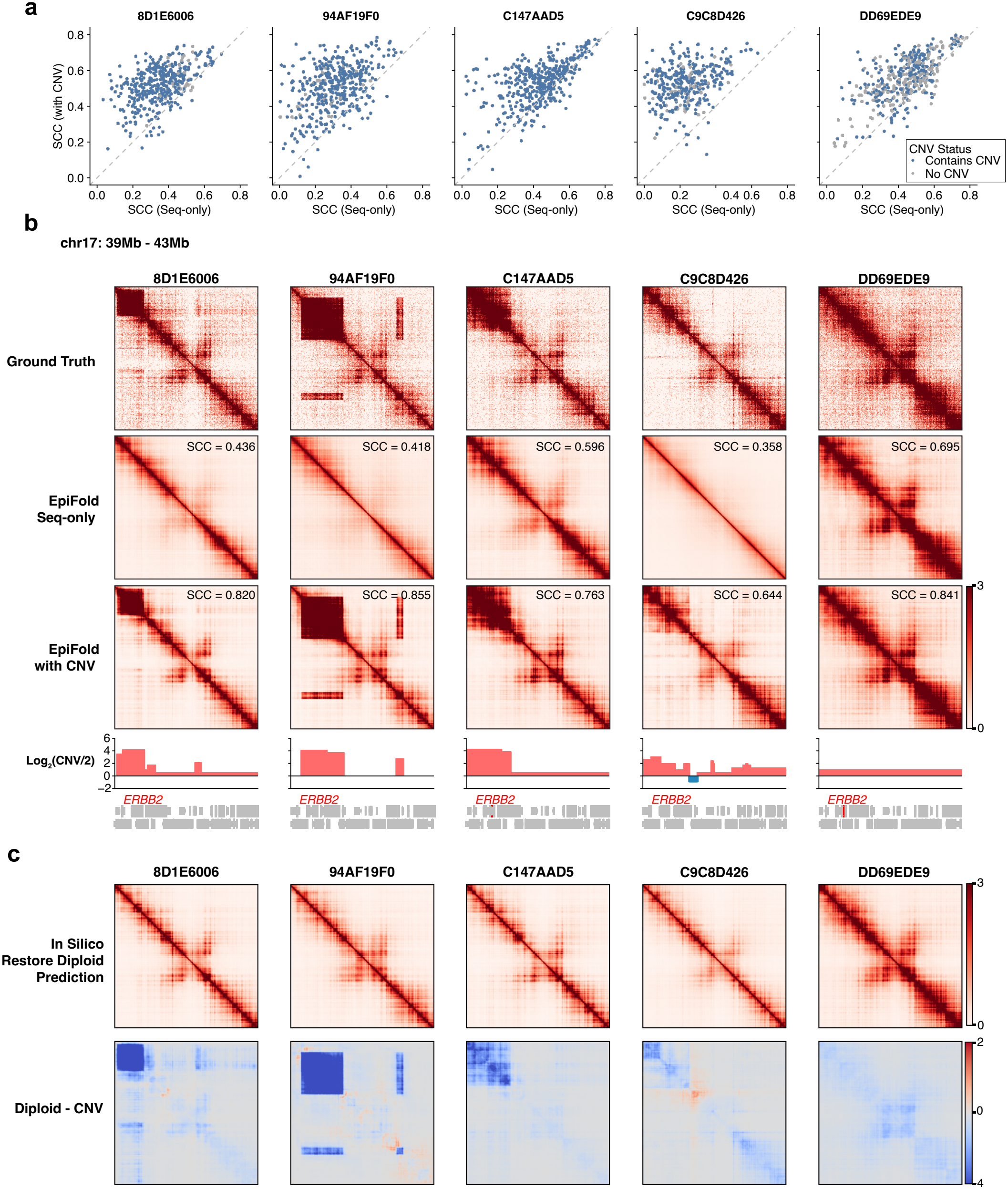
Patient-specific copy number improves cancer H3K27ac HiChIP prediction. a, Paired SCC values for Seq-only and DNA+CNV EpiFold predictions across held-out windows from five breast cancers. Points are colored by whether the window contains a called CNV, and the dashed line indicates equal performance. b, Experimental, Seq-only and DNA+CNV predictions across the ERBB2 locus for the five patients, with patient-specific CNV tracks and gene annotations shown below. The displayed CNV tracks use log_2_(CN/2); model input used the transformation described in Methods. c, In silico diploid-restoration predictions generated by resetting the CNV input to its diploid encoded value while holding sequence and model parameters fixed. Difference maps show restored-diploid minus matched-CNV prediction.

To assess how patient-specific copy number contributed to the predicted contact maps at ERBB2, we repeated each prediction with copy number set to two throughout the region, keeping the DNA sequence and model parameters fixed (Fig. 5c). With copy number set to two, the predicted ERBB2 contact maps showed less variation across patients than the original predictions. Subtracting the original CNV-aware prediction from the diploid prediction showed where and by how much predicted contact intensities changed when the patient-specific copy-number profile was reset (second row of panels in Fig. 5c). The corresponding analysis at FGFR1 is shown in Supplementary Fig. 7b.

## Discussion

In this study, we developed EpiFold, a unified framework for predicting chromatin contact maps across assays using different combinations of genomic inputs. EpiFold was applied to both intra-chromosomal and inter-chromosomal contact prediction. At a fixed resolution, increasing the genomic window size improved local contact prediction and allowed EpiFold to capture longer-range loops. Across assays, the gain from matched ChIP-seq profiles varied with the protein or histone mark. We further used EpiFold to examine predicted changes in chromatin contacts following selected structural rearrangements and to assess the effects of patient-specific copy-number alterations *in silico*.

We observed that sequence-only models recovered a larger fraction of CTCF, RAD21 and H3K4me3 contact peaks than of H3K27me3 or RNAP2 contact peaks. Sequence features at loop anchors may help explain these differences. Many cohesin-associated loops have CTCF motifs in a convergent orientation at their anchors^4,26^. H3K4me3-associated contacts frequently involve promoters, and CpG-rich promoter sequences can promote H3K4me3 deposition^21,27^. Both features could help the model recognize potential loop anchors from DNA sequence. Furthermore, many H3K27ac-associated contact peaks were difficult to predict from DNA sequence alone, highlighting the value of cell-specific epigenomic information.

Copy-number alterations can complicate the interpretation of contact maps in tumors^13,28^. For example, in their original analysis of chromatin interactions in breast cancer, Yost et al.^25^ used copy-number normalization to examine chromatin contacts at the amplified *ERBB2* locus. EpiFold offers a complementary approach. Resetting the copy-number input to a diploid baseline allowed us to examine how the predicted contacts changed within each tumor. This comparison provides candidate interactions for further experimental study.

In summary, EpiFold provides a framework for predicting chromatin contact maps from DNA sequence and cell-specific genomic and epigenomic profiles. One promising direction is to use EpiFold to screen regulatory elements *in silico* and identify those whose perturbation is predicted to alter enhancer–promoter contacts. Comparing the predicted effects across cell types could help prioritize enhancer–promoter pairs for experimental validation.

## Methods

### Data sources and genome assembly

All data analyzed in this study were obtained from publicly available resources and previously published studies; no new experimental data were generated. Dataset accessions, direct download resources, source publications and sample mappings used for Figs. 1–5 and the additional applications in Supplementary Figs. 2c,d and 3a–c are provided in Supplementary Table 1. Unless otherwise stated, genomic coordinates and reference sequence corresponded to GRCh38/hg38.

For the Fig. 1 benchmarks, we used the processed datasets and evaluation partitions released with the original Akita, Orca and C.Origami studies^14,16,17^. Akita and Orca used overlapping cell types but different preprocessing, resolutions and normalization schemes; we therefore used each study’s author-processed benchmark release rather than reconstructing targets from common raw data. Akita resources were obtained from the Basenji/Akita Google Cloud release, Orca resources from the processed Zenodo bundle (record 6234936), and C.Origami inputs from the authors’ Zenodo release (record 7226561) together with the IMR-90 Hi-C target (4DNFIJTOIGOI). We evaluated EpiFold on the published test regions and used the target representation specified for each benchmark. Full file-level provenance is listed in Supplementary Table 1.

For the long-context analysis in Fig. 2, we used HFFc6 Micro-C (4DNEX5F27GL2) from Krietenstein et al.^5^ together with H3K27ac (4DNFINRI6WOL), H3K4me1 (4DNFI3WBAYI7), H3K4me3 (4DNFIVYWZE1W), CTCF (ENCFF406SZM), H3K27me3 (ENCFF792IOR), H3K36me3 (ENCFF070SWD) and H3K9me3 (ENCFF690KUY). The HFFc6 and H1-hESC epigenomic tracks used for the optimized Fig. 1 benchmarks and their accession-specific URLs are listed in Supplementary Table 1. The supplementary H3K27ac HiChIP long-context analysis used the HCT116 H3K27ac HiChIP target described below and was evaluated using FitHiChIP^29^ calls as described below.

For Fig. 3, we analyzed six HCT116 enrichment-based chromatin-interaction assays. The H3K27ac HiChIP target was generated in parental HCT116 cells (ATCC CCL-247), and the H3K4me3 MC-ChIP target in untreated HCT116-RAD-mAC cells. Targets were H3K27ac HiChIP (GSM4053397; GSE136629)^20^, H3K27me3 HiChIP (GSE342425), CTCF ChIA-PET (4DNFI64T1MDG), RNAP2 ChIA-PET (4DNFIN6U7MPI), H3K4me3 Micro-C-ChIP (MC-ChIP; GSM8900865; GSE246346)^21^, and a RAD21 ChIA-PET contact matrix generated by merging four HCT116 datasets (GSM5983409–GSM5983412, GSE158897)^22^. Matched one-dimensional inputs were H3K27ac (ENCFF340TPS), H3K27me3 (ENCFF824RFB), CTCF (ENCFF388PVO), POLR2A/RNAP2 (ENCFF856HUR), H3K4me3 (ENCFF144ZRX) and RAD21 ChIP-seq (GSM5983425, HCT116-RAD-mAC, 0 h auxin, replicate 1, CPM-normalized bigWig). Project-processed contact matrices were converted to hg38 and the target resolution used in this study; complete provenance and source URLs are provided in Supplementary Table 1.

For inter-chromosomal prediction (Fig. 4), we used the HCT116 RAD21-mAID in situ Hi-C dataset after 6 h auxin treatment from Rao et al.^23^ (4DNFILP99QJS) together with the H3K27ac ChIP-seq signal track 4DNFIDFMNZT4. For cancer modeling (Fig. 5), we selected five breast cancer samples from the published compendium of H3K27ac HiChIP and whole-genome sequencing data^25^. The five manuscript short IDs, full GDC HiChIP sample identifiers and matched ASCAT CNV-segmentation UUIDs are listed in Supplementary Table 1; these mappings were used consistently for model training and figure labeling. The released H3K27ac HiChIP contact data were obtained in *.hic* format and converted to *.mcool* format for EpiFold preprocessing and model training.

For the leukemia-associated rearrangement example (Supplementary Fig. 3c), we used H3K27ac HiChIP from primary leukemia sample SJAUL068292_D1 (GSM5028225; subseries GSE165207, superseries GSE165209), corresponding to Fig. 3e of the original study^12^. This acute undifferentiated leukemia sample harbors a CCDC26/BENC–BCL11B rearrangement involving chromosomes 8 and 14. We used the hg38 contact map, H3K27ac HiChIP coverage track and loop calls for this sample (Supplementary Table 1). The single-nucleotide example in Supplementary Fig. 2c,d used in silico substitutions of the hg38 reference sequence and did not require an additional experimental variant dataset.

### Input and contact-map preprocessing

DNA sequence was one-hot encoded and genomic or epigenomic signals were aligned to the same genomic coordinates. EpiFold supports an adjustable number of one-dimensional signal channels; analyses in this study used only the channels specified for each experiment. Continuous tracks were handled with configurable transformations appropriate to their numerical scale, including raw values, logarithmic transformation, value capping and min-max scaling. The transformation selected for a given track was fixed within each analysis and applied consistently to training, validation and test data; exact configurations are provided with the released model configuration files.

Contact matrices were prepared at the resolution required for each task. Benchmark targets retained the resolution, normalization and output definition of the corresponding baseline model. All non-benchmark analyses used log_2_(raw contact count + 1) as the model target. The HFFc6 long-context models used 10-kb bins across 2-, 4-, 8- and 10-Mb windows. Inter-chromosomal models used 100-kb bins across paired 10-Mb loci, yielding 100 × 100 target matrices. The enrichment-based assays in Fig. 3 and the cancer H3K27ac HiChIP models used 5-kb bins across 4-Mb windows.

### EpiFold architecture

EpiFold was implemented on top of gReLU, an open-source framework for regulatory DNA sequence modeling and model development^30^. We used gReLU for genomic sequence retrieval and general model-training infrastructure, while the split-encoding strategy, multimodal genomic-bin representation, long-range contextualization, pairwise feature construction and two-dimensional contact-map decoder described below were developed specifically for EpiFold.

EpiFold predicts a two-dimensional contact map from DNA sequence and an optional set of aligned one-dimensional genomic signals. The input region is divided into consecutive intervals equal to the output contact-map bin size. For a target resolution of r base pairs and an input length L, the model therefore receives L/r genomic intervals. DNA and additional signals within each interval are processed by a shared local encoder to produce one embedding per output bin.

The ordered interval embeddings are then contextualized across the full genomic region using a Transformer-based module. Contextualized embeddings are converted into pairwise representations through the EpiFold interaction module and decoded into a two-dimensional contact matrix. The default configuration used for the comparisons in Fig. 1 contains approximately 1.8 million trainable parameters. Because the same local encoder is reused for every interval, increasing the genomic window changes the number of embeddings rather than the parameters of the local encoder.

For inter-chromosomal prediction, two genomic regions are split and encoded independently with the same shared encoder. The two sets of contextualized embeddings are then paired by the inter-chromosomal interaction module and decoded as a rectangular contact matrix in which rows and columns correspond to bins from different chromosomes. No binary contact labels are required for this formulation. The model was developed based on gReLU framework^30^.

### Model training

EpiFold models were trained with mean-squared error (MSE) loss between predicted and experimental contact matrices. For the Akita and Orca matched benchmarks, whose targets were represented as observed/expected contact values, the objective was MSE + (1 - Pearson r), where r is the Pearson correlation between predicted and target matrix entries in the minibatch. Unless otherwise stated, chromosome 10 was used for validation, chromosomes 11 and 12 were held out for testing, and the remaining eligible chromosomes were used for training. For predictions on chromosomes outside the default test set, we retrained the model using an alternative split that held out the chromosome of interest for testing. Models were optimized with AdamW using a nominal learning rate of 3 × 10^−4^ and weight decay of 0.01. The learning rate was linearly warmed from 10^−3^ of the nominal rate to the nominal rate over the first five epochs and then cosine-annealed to 1 × 10^−6^ over the remaining training epochs. Intra-chromosomal models were trained for up to 200 epochs with early stopping on validation loss, and the checkpoint with the lowest validation loss was used for downstream evaluation. Standard sequence augmentation included random positional shifts and reverse-complement transformations, with aligned inputs and targets transformed consistently where required.

In the paired EpiFold comparisons (Seq-only versus Seq+ChIP and DNA-only versus DNA+CNV), training partitions, target matrices and optimization procedures were held fixed unless explicitly stated. These comparisons assessed the contribution of the additional input modality.

### Benchmarking against Akita, Orca and C.Origami

We used the published pretrained Akita, Orca and C.Origami models without retraining^14,16,17^. For each benchmark, we evaluated EpiFold and the corresponding pretrained baseline on the same held-out genomic regions against the same experimental contact maps. The standard EpiFold input lengths were 1 Mb for Akita, 1 Mb for Orca and 2.1 Mb for C.Origami.

Optimized EpiFold configurations were then evaluated on the same benchmark targets while using additional capabilities of the framework. For Akita, EpiFold incorporated H3K27ac, H3K4me1, H3K4me3, CTCF, H3K27me3, H3K36me3 and H3K9me3 tracks in addition to sequence. For Orca, the context was extended to 4 Mb. For C.Origami, the context was extended to 8 Mb. Predictions were cropped or aligned to the same evaluation target as the baseline where required. Relative improvement was calculated as 100 × (metric_EpiFold_ − metric_baseline_)/metric_baseline_.

Performance was evaluated with the metric used for each benchmark, including Pearson correlation of contact-map values, Pearson correlation of insulation scores and the stratum-adjusted correlation coefficient (SCC). SCC was calculated using the Python implementation of HiCRep^19^ with its default settings unless otherwise stated (smoothing half-window h = 1, maximum genomic distance = 500 kb and no downsampling).

### Long-context evaluation

Four HFFc6 EpiFold models were trained on the Micro-C target with 2-, 4-, 8- and 10-Mb genomic contexts and a fixed 10-kb target resolution. Each model used DNA sequence together with H3K27ac, H3K4me1, H3K4me3, CTCF, H3K27me3, H3K36me3 and H3K9me3. Model hyperparameters were otherwise held constant. The SCC and insulation-score analyses in Fig. 2a,b were calculated across held-out test regions on chromosomes 11 and 12. For Fig. 2c, we pooled valid pairs of predicted and observed contact values across held-out regions at each genomic separation and calculated Pearson’s r. Shading extends on either side of r by half the width of the 95% Fisher z interval, calculated using the pooled pixel count.

For the independent long-context analysis in Supplementary Fig. 4, we retrained EpiFold on HCT116 H3K27ac HiChIP using 2-, 4- and 8-Mb contexts at 10-kb resolution. Long-distance interactions were called from the experimental H3K27ac HiChIP data using FitHiChIP, and their genomic-distance distribution was used only to summarize the range of detected interactions, not as a training target. The representative nested maps in Supplementary Fig. 4c illustrate the same context-length effect observed with the HFFc6 Micro-C models in Fig. 2.

### Chromosome-scale reconstruction and sequence-perturbation applications

For chromosome-scale prediction (Supplementary Fig. 3a), we used the sequence-only EpiFold encoder trained for the Orca benchmark to extract features from hg38 DNA in 4-Mb windows spaced 2 Mb apart. We averaged the 4-kb embeddings from overlapping windows, giving greater weight to window centers, then pooled 64 consecutive bins per 256-kb token. We trained a separate Transformer with a 2D convolutional decoder on H1-hESC Hi-C log observed/expected contact maps (4DNFI9GMP2J8), using chromosome 8 for validation and chromosomes 9 and 10 for testing. A single forward pass over all complete 256-kb bins produced the chromosome 10 contact map.

For sequence-perturbation analysis, experimental Hi-C maps of HAP1 cells with and without the C21S4 insertion were obtained from the original insertion study^31^. We used the sequence-only H1-hESC EpiFold model trained on 4-Mb windows at 4-kb resolution. We predicted contacts from the reference sequence and from the same sequence with the reported boundary element inserted at C21S4. For both the experimental and predicted maps, we calculated the insertion effect by subtracting the log(O/E) map without the insertion from the map with the insertion. This analysis was implemented analogously to the sequence-perturbation setup used in Orca^16^ and was intended as a qualitative capability demonstration rather than a systematic SV benchmark.

For nucleotide-level interpretation (Supplementary Fig. 2c,d), we performed in silico saturation mutagenesis across the 200-bp interval chr12:122,054,398–122,054,597 (hg38), following the general strategy used in Akita^14^. Each reference nucleotide was substituted with the three alternative bases, and mutant predictions were compared with the reference prediction from the same model. Substitution effects were summarized by an L_2_-based contact-map disruption score and visualized as log(1 + L_2_ disruption). We additionally compared reference and mutant contact maps for chr12:122,054,498 G>T and displayed their difference as mutant minus reference.

For SJAUL068292 (Supplementary Fig. 3c), we converted the junction reported in Supplementary Table 3 of Montefiori et al. from hg19 to hg38 (chr14:99,455,778 and chr8:129,446,603). We joined the 2 Mb preceding the chr14 breakpoint to the 2 Mb following the chr8 breakpoint, both in the forward orientation. For the experimental maps, breakpoints were rounded to the nearest 5-kb bin edge. We reconstructed the experimental map from the two retained cis blocks and their interchromosomal contacts, preserving the observed counts. For prediction, DNA sequence, H3K27ac coverage and a loop-anchor track derived from sample HiChIP loop calls were oriented at the reported junction. The anchor track included a manually specified BCL11B gene-body anchor. Forward and reverse-complement predictions were averaged. Across the junction, relative-distance embeddings used an effective-distance multiplier of 0.25 and interpolation weight of 0.5.

### Contact peak recall and aggregate peak analysis

For each of the six enrichment-defined HCT116 contact assays, we trained a Seq-only model and a Seq+ChIP model using the ChIP-seq track corresponding to the assay target.

Because the analysis combines HiChIP, ChIA-PET and MC-ChIP maps with distinct signal distributions, we did not apply a conventional loop caller uniformly across datasets. Instead, contact peaks were called directly in each experimental target matrix at 5-kb resolution. Matrices were converted from log_2_(contact + 1) to linear contact + 1 values, and a focal-enrichment score was calculated in a 21 × 21-bin (105 × 105 kb) patch centered on each eligible pixel pair. The score was defined as the mean signal in the central 3 × 3 bins divided by the mean signal in the four 8 × 8 corner quadrants (256 background bins total). Eligible pairs were in the upper triangle, separated by 100 kb to 4 Mb, contained at least one experimental contact within the central 3 × 3 bins, and were uniquely assigned to an overlapping 4-Mb prediction window according to pair-midpoint proximity. On held-out chromosomes 11 and 12, we retained strict local maxima in a 5 × 5-bin neighborhood above the assay-specific 95th percentile of experimental enrichment scores. We then applied two-dimensional non-maximum suppression, treating peaks as neighboring when both anchors were within 40 kb (100 kb for H3K27me3).

For each assay, both models were scored at the same experimental contact peaks and at the same background coordinates on chromosomes 11 and 12. Background sites were eligible experimental local maxima below the assay-specific experimental q95 cutoff. We used the 95th percentile of each model’s enrichment scores at these background sites as its recovery threshold. Recall was the percentage of experimental contact peaks that met the model’s threshold at the exact 5-kb bin pair (Fig. 3c). For the sensitivity analysis, we held the experimental peaks fixed and varied the background percentile for both models together from q90 to q99 in 0.25-percentile steps (Supplementary Fig. 5a).

For each assay, APA used all experimental contact peaks selected at the experimental q95 cutoff, irrespective of recovery by either model. We extracted 21 × 21-bin submatrices centered on these peaks and averaged linear contact + 1 values before scoring. APA scores were calculated as the mean signal in the central 3 × 3 bins divided by the mean signal across the four 8 × 8 corner quadrants. The experimental, Seq-only and Seq+ChIP maps were averaged over identical coordinates.

### Inter-chromosomal prediction and APA

The genome was partitioned into non-overlapping 10-Mb loci, and all eligible pairs of loci from distinct chromosomes were represented as 100 × 100 contact maps at 100-kb resolution. DNA sequence and the HCT116 H3K27ac signal track were provided for each locus. Locus pairs were randomly divided into training, validation and test partitions at an 80:10:10 ratio. The source Rao et al.^23^ study reported more than 200 experimentally supported inter-chromosomal interactions; during partitioning, the held-out test set was additionally constrained to contain 40 randomly selected reported interactions for focused final evaluation.

For each of the 40 held-out reported interactions, experimental and predicted raw-count matrices were centered on the reported interaction coordinate and a 21 × 21-bin (2.1 Mb × 2.1 Mb) submatrix was extracted. Metapileups were calculated by averaging the raw-count submatrices across interactions before display on the log_2_(mean raw count + 1) scale. The APA score was defined as the mean signal in the central 5 × 5-bin footprint divided by the mean signal in the surrounding portion of the centered 11 × 11-bin neighborhood. Experimental and predicted per-interaction APA scores were compared using a two-sided Spearman rank correlation. Larger 30-Mb × 30-Mb maps in Supplementary Fig. 6 were constructed from a 3 × 3 grid of directly adjacent, non-overlapping 10-Mb-by-10-Mb predictions. Tiles were placed according to genomic coordinates and concatenated without overlap, averaging or boundary blending.

### Copy-number-aware cancer modeling

For each of five breast cancer samples, we trained two models with identical genomic splits and H3K27ac HiChIP targets. The DNA-only model received the hg38 reference sequence, whereas the DNA+CNV model additionally received the matched patient copy-number profile. Total copy number was obtained from the Copy_Number field of matched whole-genome sequencing ASCAT segmentation calls released with the TCGA-HiChIP dataset. Segments were sorted by chromosome and genomic start coordinate and converted into a piecewise-constant, base-resolution track, assigning each segment’s total copy number to positions in its reported [Start, End) interval. Positions not covered by a segment were assigned the diploid value (CN = 2). No additional segmentation, clipping or per-sample scaling was applied. For model input, copy number was transformed as log_2_(CN/2 + 1), for which the diploid baseline is 1. For visualization in Fig. 5 and Supplementary Fig. 7 only, CNV tracks were plotted as log_2_(CN/2), so that diploid copy number is displayed at zero.

Models were evaluated on the same held-out 4-Mb windows from chromosomes 11 and 12 at 5-kb resolution. A window was labeled as CNV-containing when any genomic base in the window overlapped a segment with Copy_Number different from 2; otherwise, it was labeled copy neutral. No minimum altered-span requirement or effect-size threshold beyond non-diploid total copy number was imposed. Prediction accuracy was compared using HiCRep SCC with smoothing parameter h = 3, calculated after back-transforming predicted and observed contact maps from the log_2_(contact + 1) scale. The scatter plots in Fig. 5a show the paired SCC of DNA-only and DNA+CNV predictions for the same test windows; points are colored by local CNV status.

For in silico diploid restoration, the trained DNA+CNV model was re-evaluated after setting the complete CNV input channel in the selected 4-Mb window to its diploid encoded value of 1, corresponding to CN = 2, while leaving DNA sequence and model parameters unchanged. The difference map in Fig. 5c was calculated as restored-diploid prediction minus the original matched-CNV prediction and therefore represents the model-predicted component associated with the patient-specific CNV input.

### Code and data availability

All experimental datasets are publicly available from the source studies and repositories listed in Supplementary Table 1, which provides direct download links or repository records for the processed benchmark resources and accession-level provenance for all contact targets and auxiliary tracks. Source code and model configurations are available at https://github.com/shaojunyu/EpiFold. Trained weights, processed genomic indices and analysis scripts required to reproduce the figures are deposited at the same repository under manuscript folder (https://github.com/shaojunyu/EpiFold/tree/dev/manuscript).

## Supporting information

Supplementary Table 1. Data sources

## Acknowledgements

We thank the members of the Yue lab for proofreading the manuscript.

## Supplementary figure legends

Supplementary Figure 1 | Distribution of benchmark performance against Akita, Orca and C.Origami. Violin and box plots compare published baseline predictions with matched EpiFold predictions across the benchmark test regions. Akita and Orca comparisons are shown for H1-hESC and HFFc6 using contact-map Pearson correlation and SCC. C.Origami is compared in IMR-90 using insulation-score Pearson correlation and SCC.

Supplementary Figure 2 | Benchmark examples and nucleotide-level sequence interpretation. a, H1-hESC and HFFc6 Orca benchmark examples. Orca, experimental target, matched EpiFold and optimized EpiFold predictions are shown for the evaluated center region; the optimized EpiFold model uses a larger surrounding context shown at right. b, IMR-90 C.Origami benchmark example. The original C.Origami target is compared with matched and optimized EpiFold predictions, with the optimized model using a larger surrounding context. c, In silico saturation mutagenesis across chr12:122,054,398–122,054,597 (hg38). The heatmap shows the contact-map disruption score for each nucleotide substitution on the log(1 + L_2_ disruption) scale, with a sequence-based summary above. The marked position is chr12:122,054,498. d, Predicted reference and G>T mutant contact maps for the displayed interval chr12:121,595,746– 122,513,249, together with the mutant-minus-reference difference map. Arrowheads mark the substituted position. These panels illustrate model sensitivity to nucleotide substitutions; no experimental variant-effect measurement is shown.

Supplementary Figure 3 | Chromosome-scale reconstruction and sequence-perturbation prediction. a, Experimental H1-hESC Hi-C and EpiFold prediction for chromosome 10 (hg38, chr10:0–133,632,000). Each 522 × 522 map is shown at 256-kb resolution. The tracks at right show the corresponding compartment (PC1) and insulation profiles. b, Boundary-element insertion at C21S4 (chr6: 74.06–76.06 Mb), using experimental Hi-C data from the original insertion study^31^. Rows show experimental HAP1 Hi-C and predictions from the sequence-only H1-hESC EpiFold model. Columns show contacts without the insertion, with the insertion, and the difference (with minus without insertion). Arrows mark the insertion site. c, Experimental, reconstructed and EpiFold-predicted H3K27ac HiChIP maps of the BENC/CCDC26–BCL11B rearrangement in primary leukemia sample SJAUL068292 (GSM5028225), corresponding to Fig. 3e of the original study^12^. The left map shows a 1-Mb reference window centered on each breakpoint. The middle and right maps show observed and predicted contacts, respectively, within 1 Mb on each side of the reconstructed junction. All maps use 5-kb bins and a shared color scale. Dashed lines separate contacts within and between fragments. Teal corners mark contacts between BCL11B and the BENC enhancer cluster in all three maps.

Supplementary Figure 4 | Long-distance interactions and long-context EpiFold performance in H3K27ac HiChIP. a, Genomic-distance distribution of HCT116 H3K27ac HiChIP interactions called with FitHiChIP, with the inset summarizing distance categories. b, SCC for H3K27ac HiChIP EpiFold models using increasing genomic contexts at fixed resolution. c, Experimental H3K27ac HiChIP and predicted contact maps across nested genomic windows at the same locus. Arrows highlight long-range contacts visible in the larger-context maps.

Supplementary Figure 5 | Sensitivity of contact peak recall to the recovery threshold and aggregate peak analysis. a, Recall for the fixed set of experimental contact peaks defined for each assay in Fig. 3c. Only the recovery threshold varied, from q99 to q90 of each model’s scores at the shared background sites in 0.25-percentile steps. Points mark recall at q95, as shown in Fig. 3c. b, Aggregate experimental, Seq-only and Seq+ChIP maps are shown for all experimental contact peaks, regardless of recovery by either model, in H3K27ac HiChIP, H3K4me3 Micro-C-ChIP (MC-ChIP), RNAP2 ChIA-PET and RAD21 ChIA-PET. Within each assay, the three maps use the same peaks and color scale as described for Fig. 3d.

Supplementary Figure 6 | Reconstruction of larger inter-chromosomal contact maps. a, Experimental and EpiFold-predicted inter-chromosomal contact maps for chr18 (0–30 Mb) and chr20 (30–60 Mb). b, Corresponding maps for chr11 (50–80 Mb) and chr14 (10–40 Mb). Predictions were constructed from a grid of directly adjacent, non-overlapping 10-Mb locus-pair outputs at 100-kb resolution and concatenated according to genomic coordinates without overlap, averaging or boundary blending. Dashed lines indicate tile boundaries in the predicted maps.

Supplementary Figure 7 | CNV-aware prediction at a second cancer locus. a, Experimental, Seq-only and DNA+CNV H3K27ac HiChIP maps across the FGFR1 region for the five breast cancer patients, with patient-specific CNV tracks and gene annotations shown below. EIF4EBP1 is labeled in red within the FGFR1 region. The displayed CNV tracks use log_2_(CN/2); model input used the transformation described in Methods. b, In silico diploid-restoration predictions and restored-diploid minus matched-CNV difference maps for the same locus.

