## Supplementary Figures 1-7 for "EpiFold predicts chromatin organization across genomic scales and biological settings"

### Supplementary Figure 1

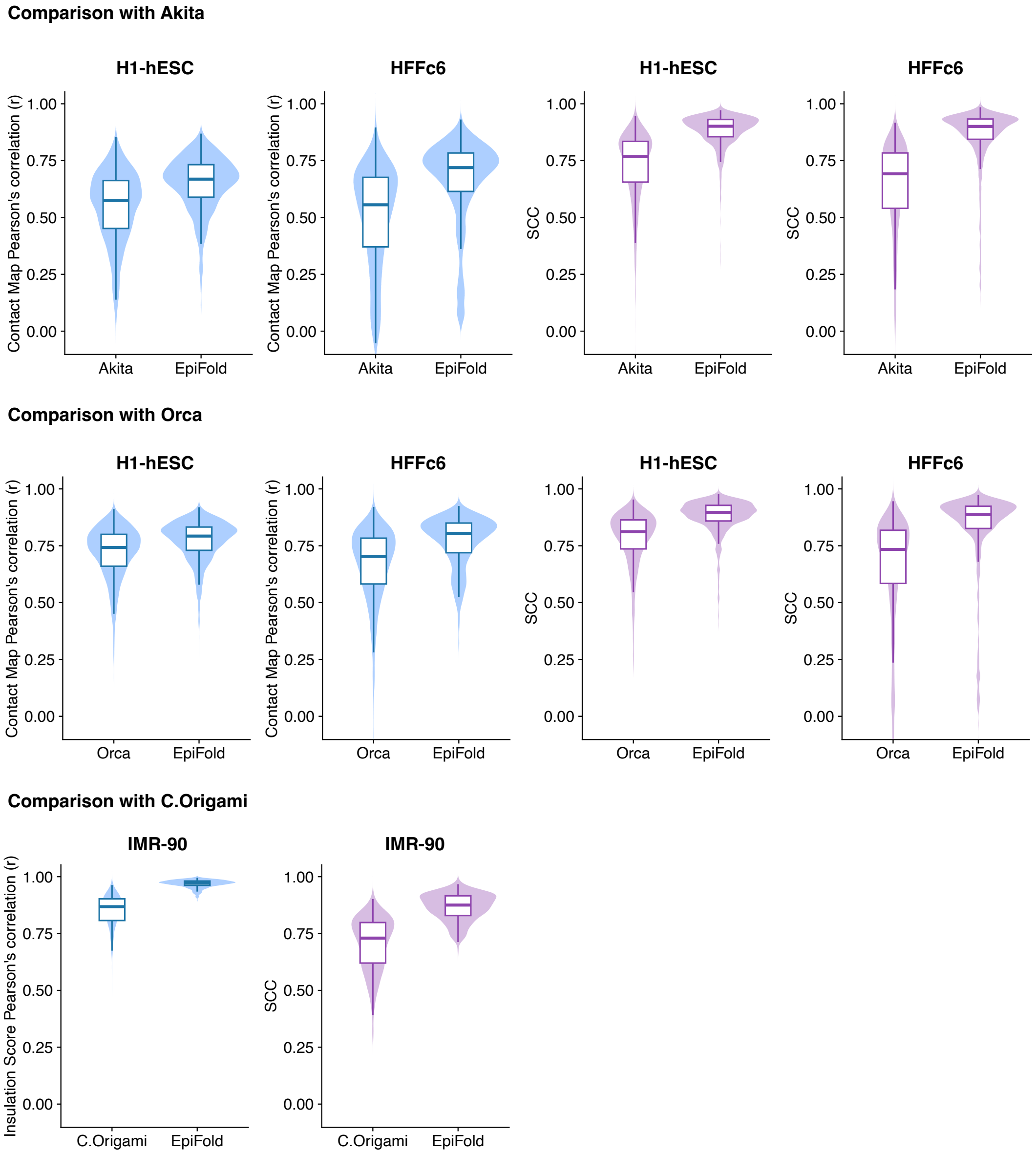

### Supplementary Figure 2

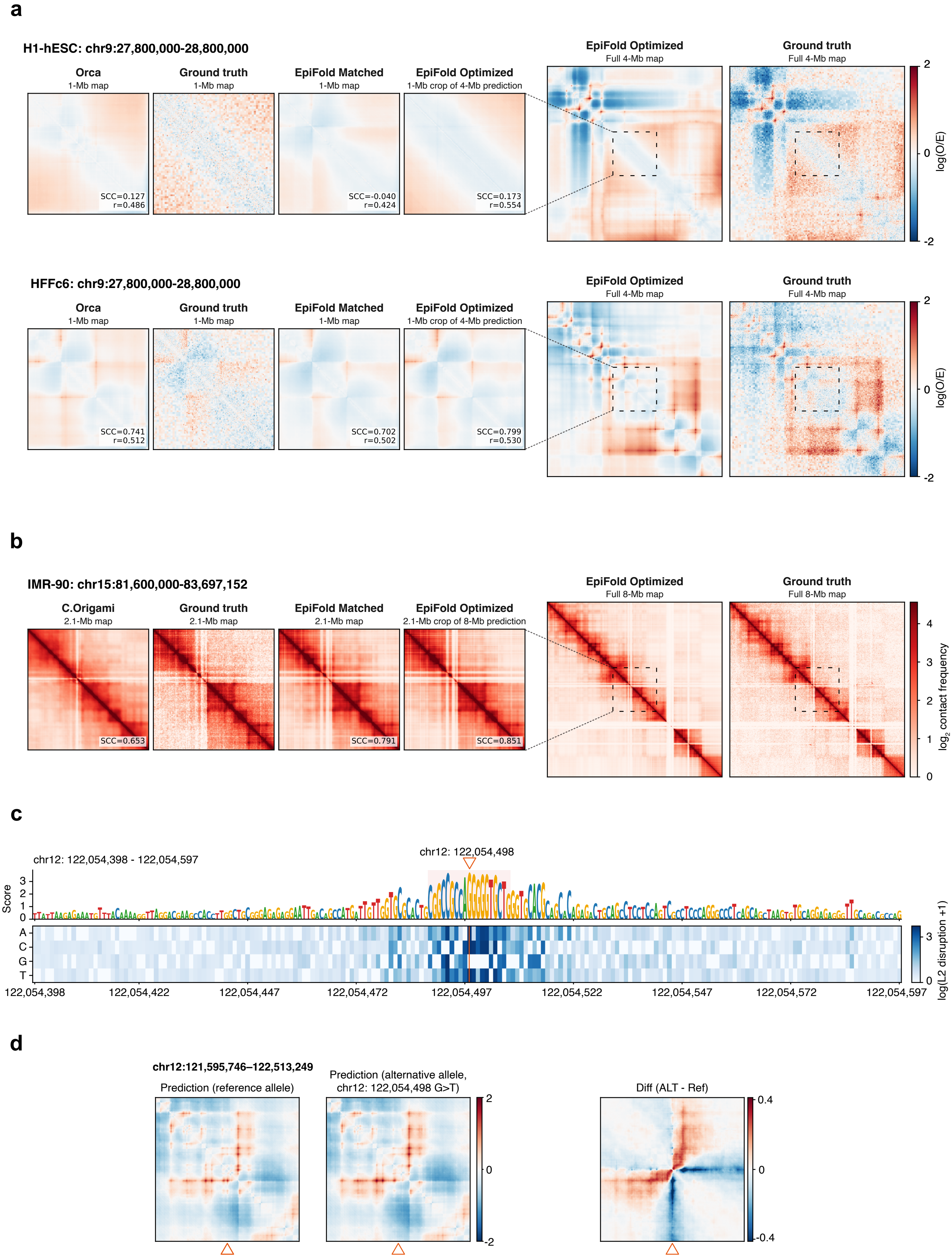

**a**

**Whole Chromosome 10 Prediction in H1-hESC Cells**

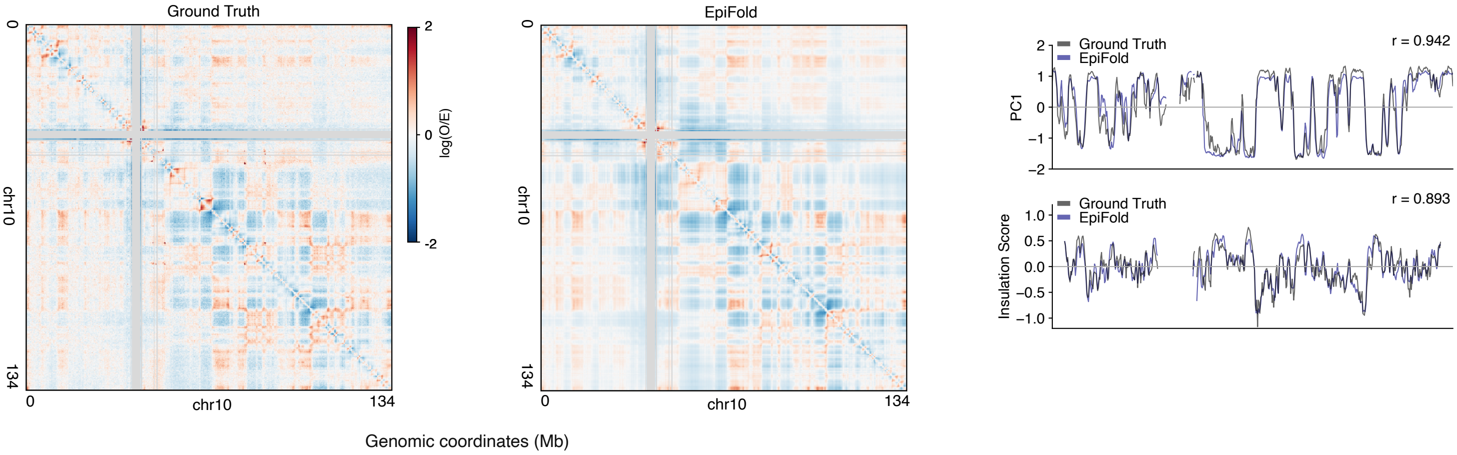



**b** **Boundary-element insertion at C21S4**

chr6: 74.06–76.06 Mb

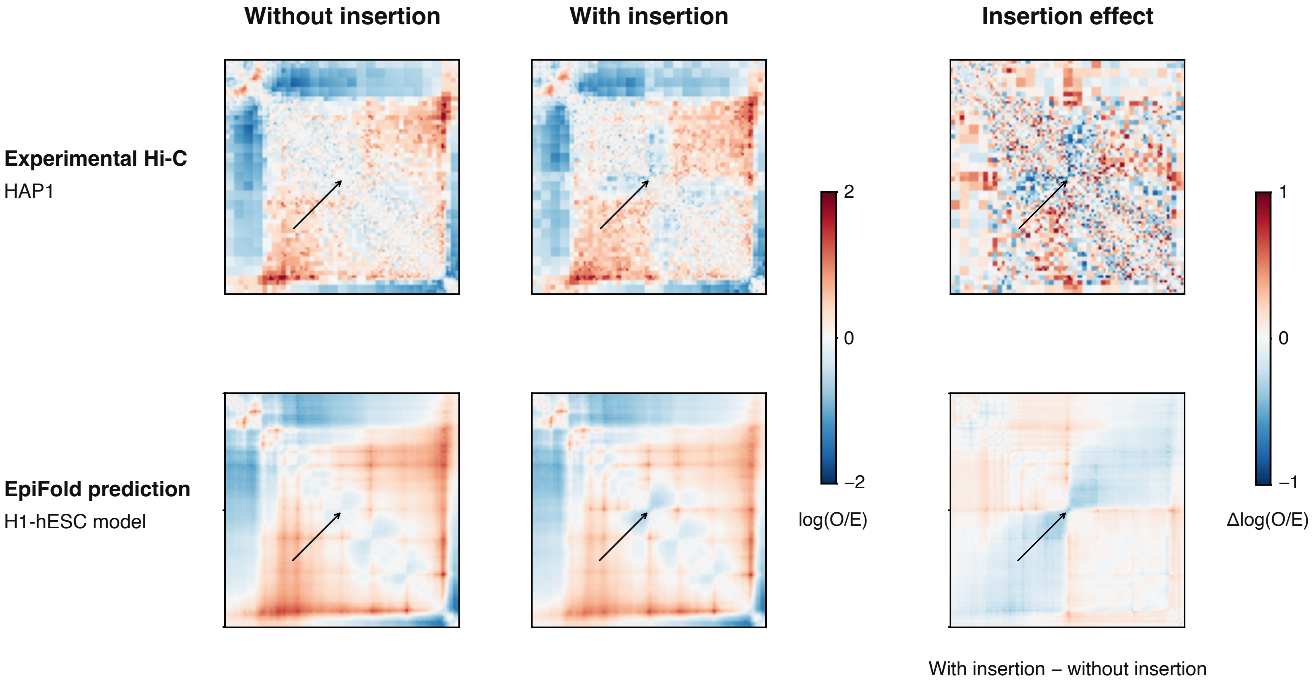



**c** **BENC/CCDC26–BCL11B translocation in SJAUL068292**

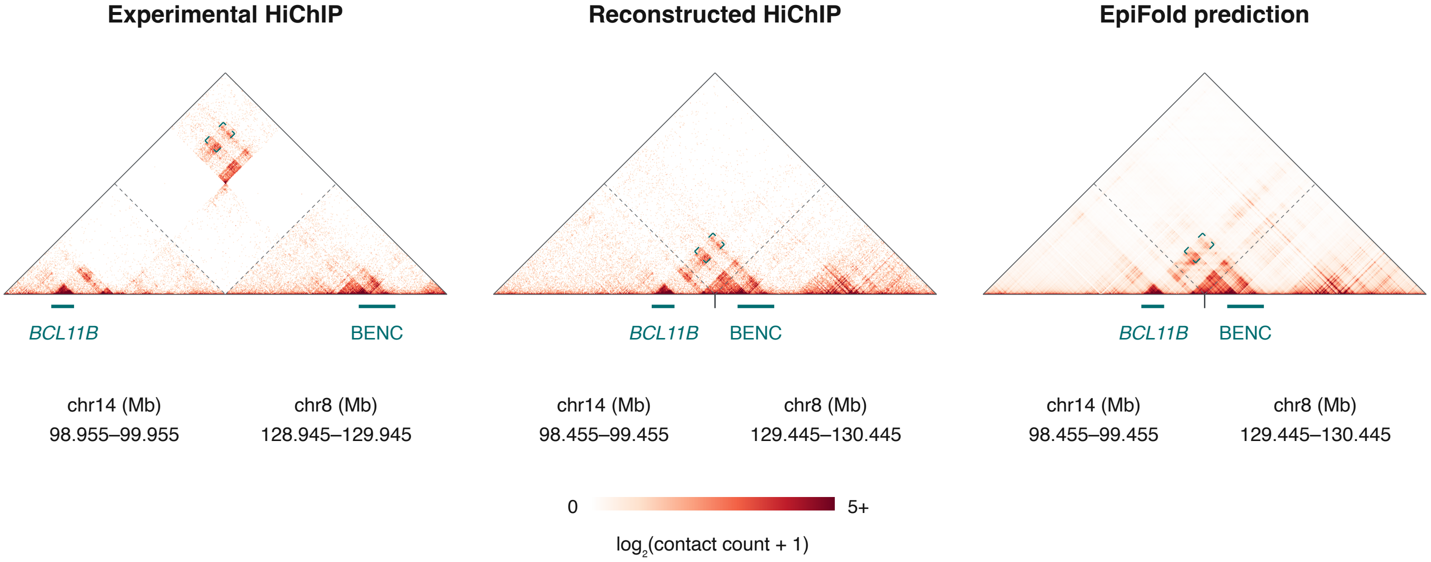

### Supplementary Figure 4

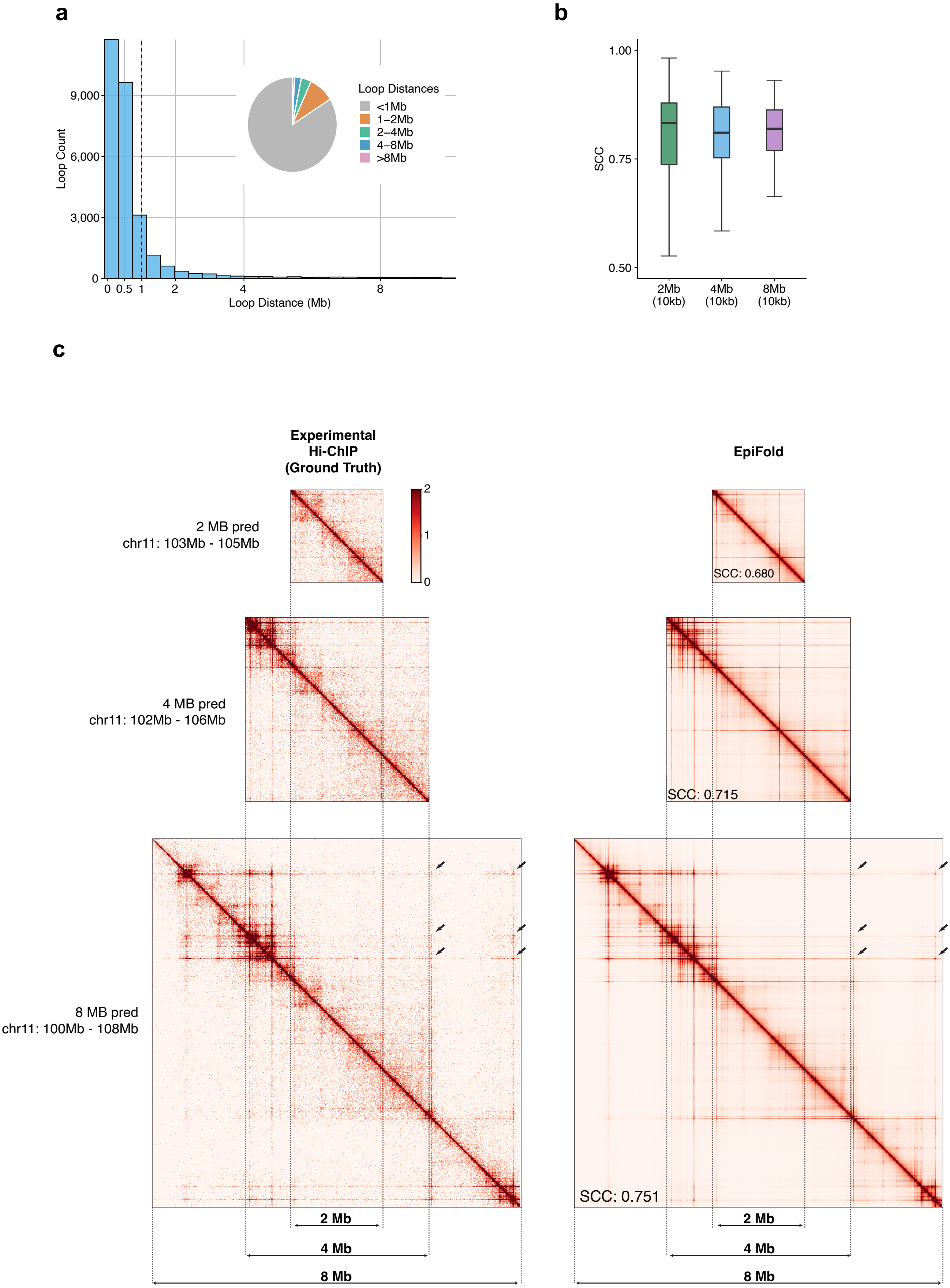

### Supplementary Figure 5

**a**

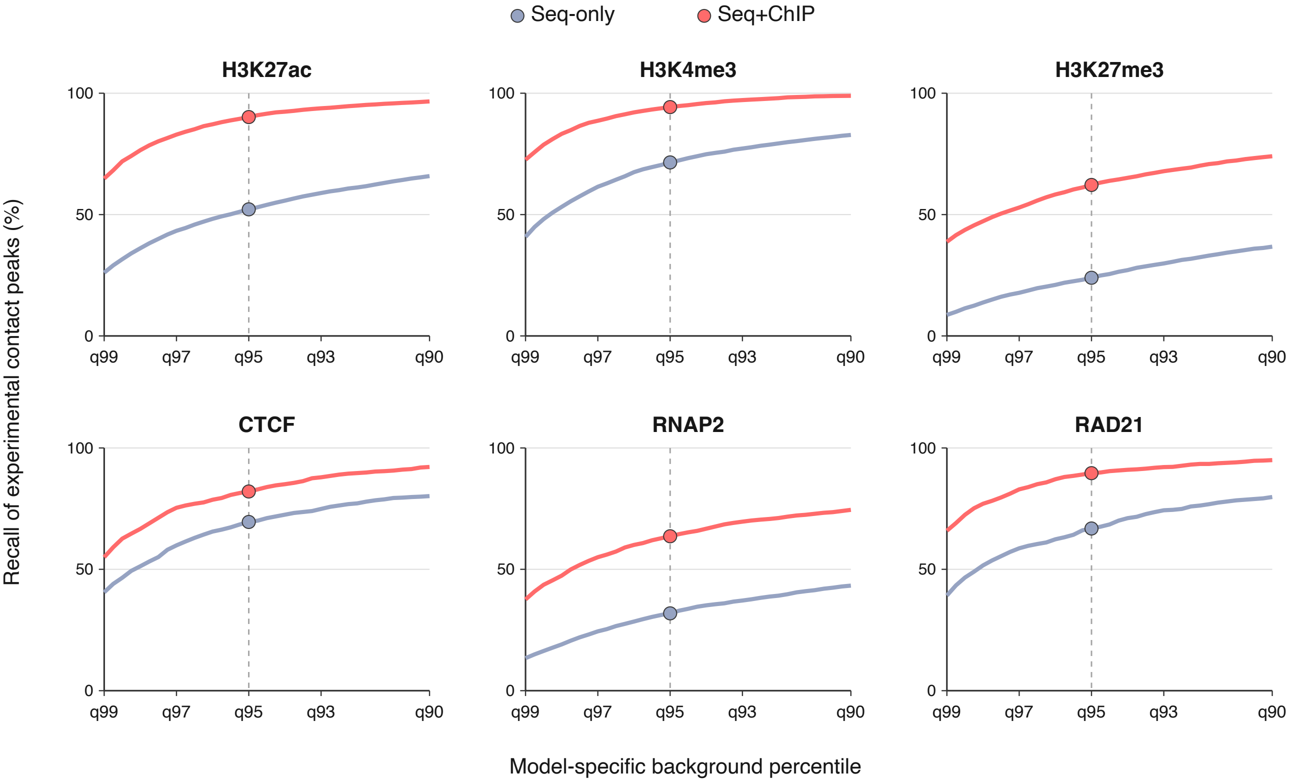


**b**

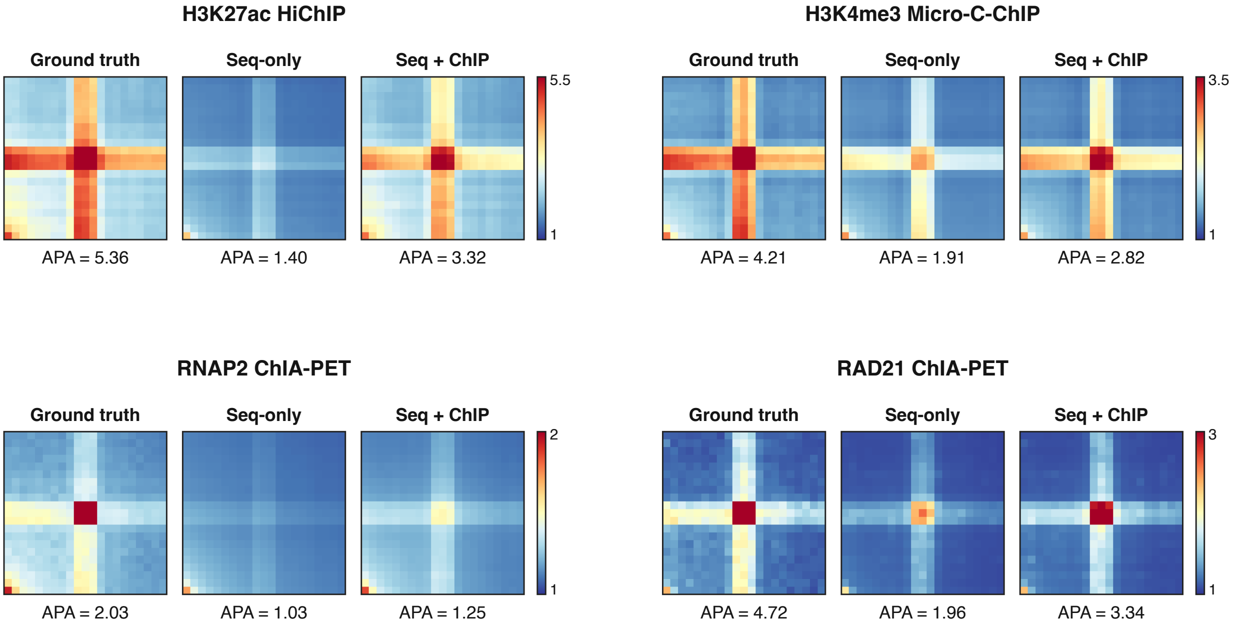

### Supplementary Figure 6

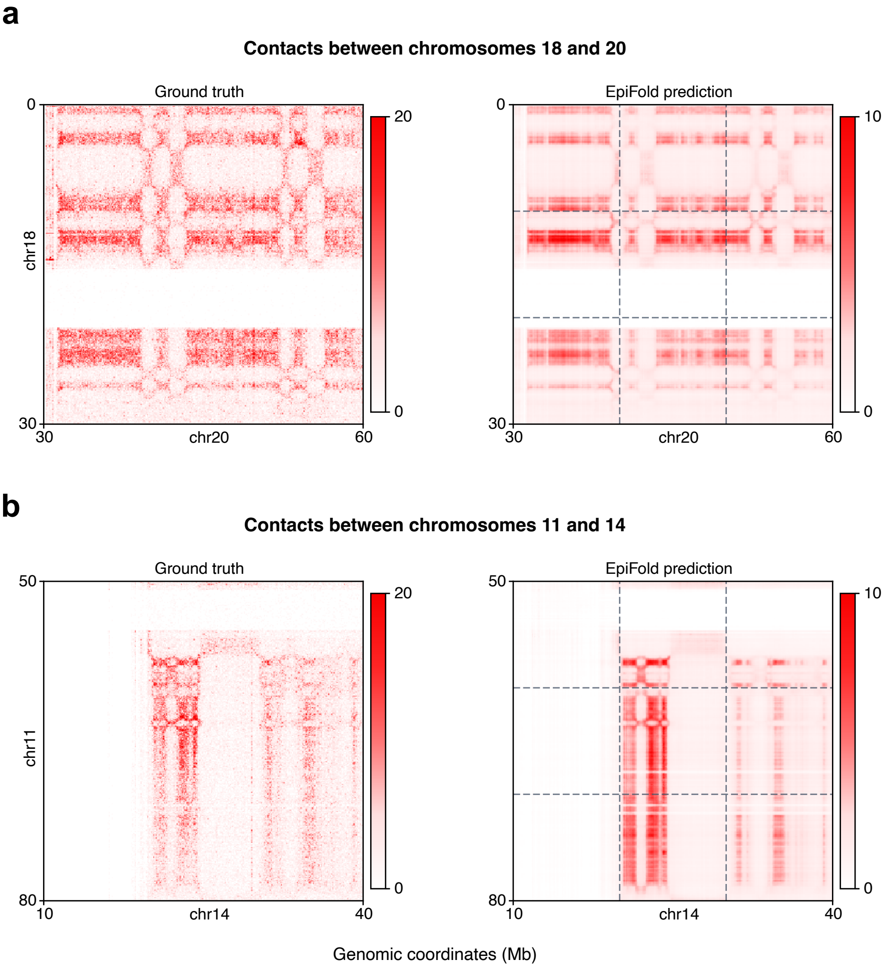

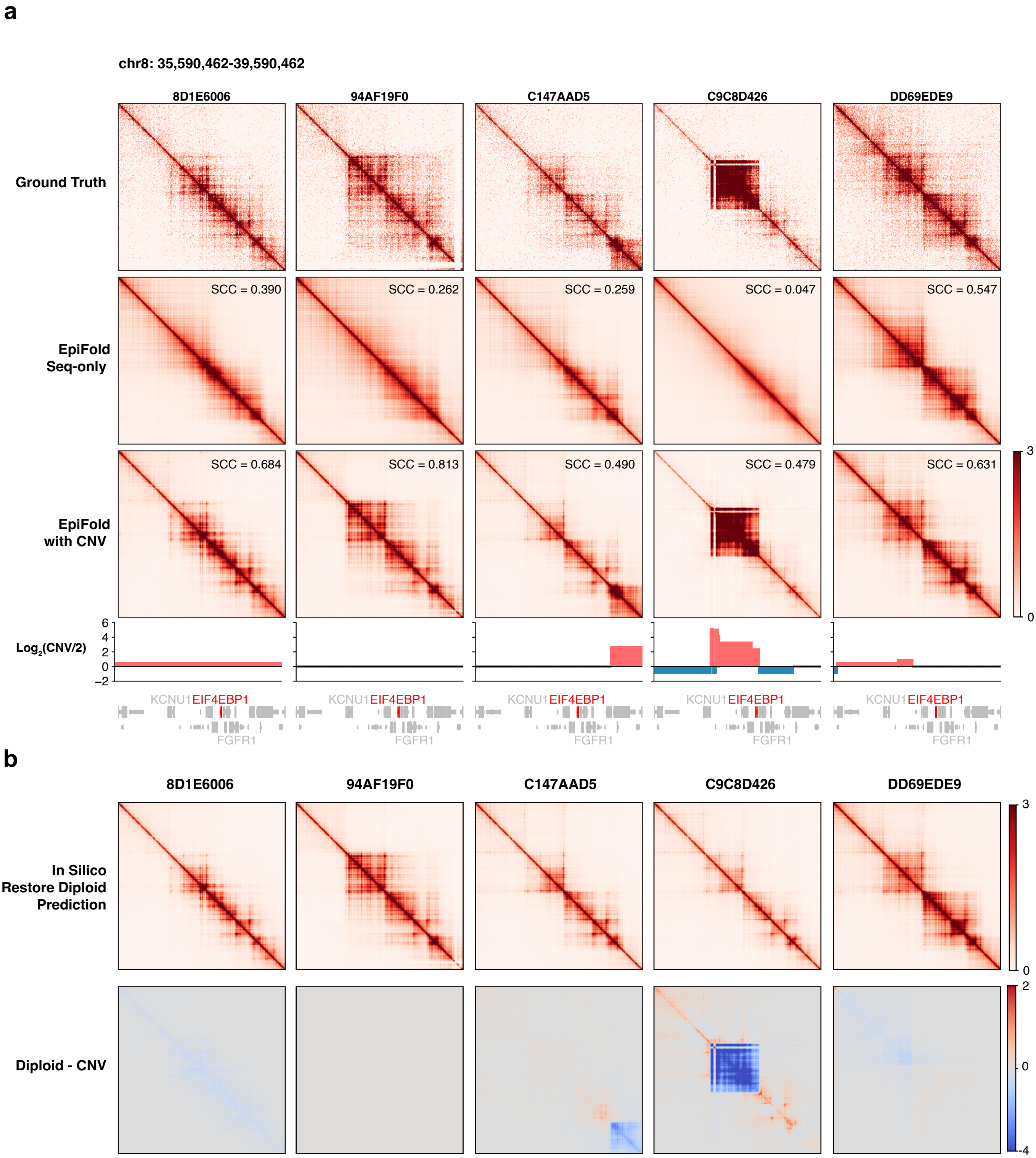

a
chr8: 35,590,462-39,590,462
8D1E6006
94AF19F0
C147AAD5
C9C8D426
DD69EDE9
Ground Truth
EpiFold Seq-only
SCC = 0.390
SCC = 0.262
SCC = 0.259
SCC = 0.047
SCC = 0.547
EpiFold with CNV
SCC = 0.684
SCC = 0.813
SCC = 0.490
SCC = 0.479
SCC = 0.631
3
0
$Log_2$(CNV/2)
6
4
2
0
−2
KCNU1 EIF4EBP1 FGFR1
KCNU1 EIF4EBP1 FGFR1
KCNU1 EIF4EBP1 FGFR1
KCNU1 EIF4EBP1 FGFR1
KCNU1 EIF4EBP1 FGFR1
b
8D1E6006
94AF19F0
C147AAD5
C9C8D426
DD69EDE9
In Silico Restore Diploid Prediction
3
0
Diploid - CNV
2
0
-4
